# Conservation of regulatory elements in bacterial genomes

**DOI:** 10.64898/2026.12.04.771183

**Authors:** Ekaterina S. Mikhailova, Mikhail S Gelfand

## Abstract

Regulation of gene expression involves elements located in intergenic regions: transcription factor binding sites, promoters, non-coding RNAs, and terminators. Purifying selection on intergenic regions has previously been demonstrated, and conserved sequences are used to predict regulatory elements by phylogenetic footprinting and shadowing. These methods, however, are designed for comparisons across species. We therefore examined regulatory elements at the level of within-species variation. We compared the fraction of polymorphic positions in regulatory elements with that in flanking regions, in 3,760 *Escherichia coli* genomes and in 424 *Bacillus subtilis* genomes. We found greater conservation, relative to flanking regions, for transcription factor binding sites, promoter elements, and non-coding RNAs. Conservation also varied across different parts of regulatory elements, including the hairpin stem, loop, and poly-U tract of terminators and paired and unpaired positions of non-coding RNAs in *B. subtilis*. Thus, analysis of within-species variation can reveal regulatory elements through differences in sequence conservation between the elements and their surrounding regions.

## Introduction

Bacterial intergenic regions carry a diverse set of regulatory elements, including transcription factor binding sites, promoters, terminators, and non-coding RNAs. These elements affect gene expression through various regulatory mechanisms and allow bacteria to coordinate cellular processes and respond to changing environmental conditions [1]. Promoters initiate transcription through recognition by sigma factors, which bind proximal and distal promoter elements. Different sigma factors are active under different physiological conditions. The primary ones are the housekeeping sigma factors σ⁷⁰ in *Escherichia coli* and σᴬ in *Bacillus subtilis*, which recognize the −35 and −10 promoter elements, with consensus sequences of TTGACA and TATAAT, respectively [2, 3]. Transcription factors regulate initiation of transcription by binding to specific sites

in the genome. The number and genomic distribution of these sites vary between factors, ranging from local regulators with few target sites to global regulators that control large sets of genes [4, 5]. Terminators signal the end of transcription. In rho-independent termination, an RNA hairpin followed by a poly-U tract promotes release of the RNA polymerase [6]. Non-coding RNAs can act at different stages of gene expression through diverse mechanisms, including changes in RNA structure triggered by binding of small molecules, as well as interactions with proteins or complementary RNA sequences [7, 8].

Mutations in regulatory elements can alter their function and disrupt gene regulation, making these regions potential targets of purifying selection. Previous studies have shown that bacterial intergenic regions, including their regulatory elements, are subject to purifying selection [9–11]. Conservation has also been used in comparative approaches for identifying regulatory sequences. In phylogenetic footprinting, candidate regulatory elements are detected as conserved regions among orthologous sequences from related genomes [12, 13]. A similar approach, phylogenetic shadowing, extends this logic to closely related species by comparing several species at short evolutionary distances to detect functionally constrained regions [14, 15]. However, it is not clear whether the same principle can be applied at the level of within-species variation. The availability of large collections of bacterial genomes now makes it possible to examine polymorphisms in thousands of strains within a species, comparing the density of polymorphisms in regulatory elements and their flanking regions.

Here, we study conservation of regulatory elements using large collections of *E. coli* and *B. subtilis* genomes. We compare the fraction of polymorphic positions within transcription factor binding sites, promoter elements, transcription terminators, and non-coding RNAs with that in the respective flanking regions. We further examine patterns of conservation across different parts of regulatory elements, including positions in promoter elements, RNA secondary structure, and terminator structural components. This approach allows us to assess overall conservation within regulatory elements and variation in conservation across their functional and structural features.

## Materials and Methods

### Genomic data

*E. coli* and *B. subtilis* genomes and corresponding GFF annotation files were obtained from the `RefSeq` database [16]. Only assemblies at the chromosome or complete genome level were included. The dataset comprised 3,760 *E. coli* genomes representing 3,640 strains and 424 *B. subtilis* genomes representing 404 strains. The list of genome and strain accessions is available as (Supplementary Table S1).

To characterize the genetic diversity of the E. coli dataset, genomes were assigned to phylogroups using `ClermonTyping v24.02` with the `--minimal` option [17]. Average nucleotide identity (ANI) was calculated for 1,000 randomly selected genome pairs within each phylogroup using `pyfastani v0.6.2` with the default parameters (Supplementary Table S2) [18].

### Orthologous groups

For *B. subtilis*, orthologous groups were built using `ProteinOrtho v6` with the default parameters [19].

To reduce computational demands, *E. coli* genomes were first clustered based on genomic similarity using `PopPUNK v2.7.0` [20]. The resulting clusters were divided into seven sets of approximately 600 genomes, with larger PopPUNK clusters split across multiple sets (Supplementary Table S1). Orthologous groups were constructed independently for each set using `Panaroo v1.5.2` with the `--clean-mode strict` and `--remove-invalid-genes` options. The resulting orthologous groups were then merged using the `panaroo-merge` command [21].

To assess the effect of orthology inference method on the results, orthologous groups for *B. subtilis* were additionally constructed using `Panaroo v1.5.2` with the same parameters as described above. `Panaroo` produced more single-gene groups and split some multi-gene groups identified by `ProteinOrtho`. Despite these differences, the main pattern of TFBS conservation remained unchanged (Supplementary Figure S1).

### Orthologous intergenic regions

We selected intergenic regions (IGRs) located between two annotated coding sequences (CDSs) with no other annotated genomic features between them. IGRs were considered orthologous if their flanking CDSs belonged to the same pair of orthologous groups across genomes. Intergenic regions were further classified according to the orientation of their flanking CDSs as convergent, divergent, or co-oriented, depending on whether the CDS were transcribed towards each other, away from each other, or in the same direction, respectively.

Within each group of orthologous IGR, sequences containing more than 20% unknown nucleotides (N) or with lengths below half or above double median length of the group were removed. Only IGRs with a median length above 30 bp and represented by at least 200 sequences in *B. subtilis* or 2,000 sequences in *E. coli* were included in further analysis.

### Intergenic region alignment

Orthologous IGR sequences were aligned using MAFFT v7 with the FFT-NS-i method and a maximum of two refinement iterations [22].

### Regulatory elements data

For *E. coli*, regulatory elements were obtained from `RegulonDB v12.5.0` [23]. Transcription factor (TF) binding sites (TFBSs) and promoters were assigned in this

database to three confidence levels: weak, strong, and confirmed. Weak evidence corresponds to indirect evidence, including computational predictions. Strong and confirmed levels require direct physical or genetic evidence. Only entries classified as strong or confirmed were retained. Weak evidence sites were additionally analyzed separately and showed a similar effect (Supplementary Figure S2). Terminators were analyzed without additional confidence filtering, as no such classification was available. TFBS sequences included the annotated binding site together with 10 bp of additional sequence on each side. Promoter sequences covered 81-bp regions from 60 bp upstream to 20 bp downstream of the transcription start site, containing the annotated proximal and distal promoter elements. Terminator sequences included the annotated terminator and an additional 10 bp of flanking sequence on each side. TFs were assigned to families based on the `KEGG v120.0` classification [24]. These families were further grouped by DNA-binding domain type using `SUPFAM` superfamily annotations from `UniProt release 2026_04` [25].

For *B. subtilis*, experimentally supported regulatory elements were obtained from `DBTBS` [26]. The database provided annotated regulatory elements with flanking sequences of varying length. TFBS sequences included the annotated binding sites, promoter sequences included the annotated proximal and distal promoter elements, and terminator sequences included the annotated hairpin and poly-U tail.

Non-coding RNA sequences and functional annotations for both species were obtained from `Rfam v15.0` [27]. The analysis included riboswitches, thermoregulators, attenuators, cis-regulatory leader elements, small RNA genes, and antisense RNA genes. Transfer and ribosomal RNAs were excluded. To obtain secondary structure annotations, the sequences were aligned to the corresponding Rfam covariance models using `Infernal v1.1.4` [28]. The resulting structural alignments were used to identify paired and unpaired positions in the RNA sequences.

### Mapping regulatory elements

Regulatory elements were mapped to intergenic regions of respective species using `BLASTN v2.13.0+` with the E-value threshold of 1 × 10⁻⁶, the word size of 7, and `max_target_seqs` set to 500 for *B. subtilis* and 5,000 for *E. coli* [29]. Additional sequences surrounding the annotated regulatory elements were included in the BLASTN queries to provide sufficiently long sequences for identification. The hit with the highest bitscore was selected and retained if sequence identity was at least 95% and the query sequence was covered with no more than one unaligned nucleotide at either end. The BLASTN hit was used to determine the position of the annotated regulatory element in the IGR alignment, accounting for gaps in the BLASTN alignment. The regulatory element and flanking regions of the same length were then extracted from the IGR alignment. Sequences extending beyond the IGR boundaries were excluded.

For terminators, only the downstream flanking region was used, as the upstream region often overlaps with a coding sequence. For non-coding RNAs, both flanking regions were used when available. Otherwise, the single available flank was used to retain more sequences given the limited number of non-coding RNAs. For structural analysis only the regulatory element itself was considered.

### Polymorphism analysis

A polymorphic position was defined as an alignment position containing a nucleotide substitution or a gap. Positions for which the alternative state was observed in only one sequence across the entire alignment (singletons) were not counted as polymorphic. The analysis was also repeated for *E. coli* TFBS using minimum occurrence thresholds of 5, 10, 50 and 100 sequences. No substantial changes were observed in the results (Supplementary Figure S3). Sequences in which more than two-thirds of the regulatory element positions contained gaps were excluded from the analysis. Alignments in which more than 20% of sequences exceeded this threshold were excluded entirely.

The fraction of polymorphic positions within each regulatory element was calculated as the number of polymorphic positions divided by the element length. The fraction of polymorphic positions in the surrounding regions was calculated as the mean of the fractions in the left and right flanking regions. The fractions of polymorphic positions in the left and right flanks of TFBS were also compared using the paired Wilcoxon signed-rank test. For terminators and non-coding RNAs, only the available flanking region was used when a flank on one side was unavailable, as described above

### Conservation metrics

The polymorphism fraction within each regulatory element was plotted against the mean polymorphism fraction in its flanking regions, with the diagonal (y = x) representing equal polymorphism fractions. A neutral zone was constructed around the diagonal using a randomization procedure described below, representing a range of small differences between polymorphism fractions in regulatory elements and their flanking regions. Points above the upper boundary of the zone represented regulatory elements having significantly lower polymorphism fractions than their flanking regions, whereas points below the lower boundary represented elements with higher polymorphism fractions. The binomial test was used to assess whether the numbers of elements above and below the randomization zone differed from the Bernoulli distribution.

For TFBS this analysis was repeated separately for each *E. coli* phylogroup. For phylogroups containing more than 300 genomes, additional non-overlapping subsamples of 300 genomes were selected and analyzed separately. Phylogroup G was excluded due to its small size.

Because many promoters had no detected polymorphic positions, promoter polymorphism was analyzed as a binary variable, indicating the presence or absence of polymorphisms. Differences in the occurrence of polymorphisms were assessed using McNemar’s test for three comparisons: proximal element versus the surrounding region, distal element versus the surrounding region, and proximal element versus distal element. In addition, association between occurrence of polymorphisms in the proximal and distal promoter elements was assessed using the χ²-test of independence.

The relative conservation was calculated as the ratio of the fraction of polymorphic positions within the regulatory element to the fraction of polymorphic positions in the surrounding regions. A pseudocount of 0.001 was added to both values to avoid division by zero. The ratio was transformed using the base-2 logarithm for visualization. The median of the resulting log_2_ ratios was calculated.

Proportions of elements above and below the neutral zone in co-oriented and divergent intergenic regions were compared using Fisher’s exact test.

### Randomization analysis

All columns with polymorphic positions within each regulatory element and its flanking regions were randomly redistributed across the entire sequence 5,000 times. At the factor level, the identified polymorphic positions were instead integrated for all binding sites and their flanking regions and randomly redistributed across the entire set of sequences for that factor. For each randomization, the polymorphism fractions were recalculated and the orthogonal distance from the diagonal (y = x) was determined. At the factor level, the polymorphism fractions were first averaged across binding sites. One standard deviation of the resulting distances was used to define the neutral zone around the diagonal.

### Functional conservation of regulatory elements

For σ^70^ promoters in *E. coli* and σ^A^ promoters in *B. subtilis*, polymorphism was analyzed separately at each position of the −10 and −35 promoter elements and their flanking regions. All mapped promoter sequences were oriented according to the direction of transcription. The fraction of promoter sequences containing a polymorphism at each position was counted, and the resulting distributions were visualized as histograms. Sequence logos were generated from all mapped promoter sequences using `WebLogo 3` with default parameters [30].

For non-coding RNAs positions were classified as paired if they participated in a complementary base pair and as unpaired otherwise. Differences in the polymorphism fractions between paired and unpaired positions were evaluated for each RNA using the Wilcoxon signed-rank test. Polymorphism in *B. subtilis* terminators was analyzed separately in the hairpin stem, hairpin loop, and poly-U tail. Differences in the polymorphism fractions among these regions were assessed using the Friedman test, followed by the pairwise Wilcoxon signed-rank tests with the Holm correction for multiple comparisons. This analysis was not performed for *E. coli* because corresponding structural annotations were not available.

For paired positions in RNA structures and terminator stems, we also calculated the frequency of each nucleotide-pair combination across the alignment and examined the presence of compensatory substitutions — changes from one canonical Watson-Crick base pair to another.

### Palindromicity of TFBS

To assess whether conservation of binding sites depends on their palindromicity, we calculated the palindromic ratio for each transcription factor and compared it with conservation (log_2_ ratio of polymorphism fractions in the site and in the flanks) using Spearman’s rank correlation. Positions of a site were paired symmetrically relative to its center. To exclude weakly conserved positions, only pairs with information content (IC) ≥ 1 bit at both positions were considered significant. IC was calculated from the consensus sequences of the sites of each factor with a small-sample correction [31]. Factors with sites of different lengths were excluded. The threshold was selected from the tested values (0.2–1.4 bits) as the one at which almost all significant pairs were palindromic while their number remained sufficient (Supplementary Figure S4). The palindromic ratio was defined as the number of significant palindromic pairs divided by the total number of pairs.

### Software and statistical analysis

Custom scripts written in `Python v3.11.9` were used to extract and filter orthologous intergenic regions, run BLASTN searches and process the resulting hits, calculate polymorphism, and perform randomization analyses. The Python analyses used `Biopython, gffutils` and `NumPy,` together with modules from the Python standard library. Statistical analyses and data visualization were performed using `R v4.4.1` and `RStudio v2024.04.02+764` with the `tidyverse v2.0.0, patchwork v1.3.2, magick v2.9.1, ggpubr v.0.6.0` packages. Unless otherwise stated, statistical tests were two-sided and the statistical significance was assumed at *p* < 0.05.

## Results

### Transcription factor binding sites

We first compared the fraction of polymorphic positions within each regulatory element with that in flanking regions of the same length. Differences between the element and its flanks were visualized using scatter plots, with the diagonal corresponding to equal polymorphism and a neutral zone around it defined based on randomization as described in *Materials and Methods*. Elements above the zone have a lower polymorphism fraction than their flanking regions, whereas elements below the zone have a higher polymorphism fraction.

We identified 1348 TF-binding sites in the *E. coli* intergenic regions and 202 in the *B. subtilis* intergenic regions. Among the binding sites outside the neutral zone, 73.8% of *E. coli* sites were above the zone. A similar pattern was observed in *B. subtilis*, where 84.3% sites were above (Figure 1a, b; Table 1). The result was reproduced in *E. coli* phylogroups A, B1, B2, D and F, including subsamples of 300 genomes (Supplementary Table S2). However, both the differences in the conservation between sites and flanks, and the statistical significance of the observations in the phylogroups were slightly smaller. The fraction of above-the-zone sites in these phylogroups ranged from 62,3% (F, with only 115 genomes) to 70,4% (B1), and it was even smaller in the 300-strain subsets (up to 67,8%). Still, while the number of strains is important, as more polymorphisms may be observed, the overall observations are robust. On the other hand, in phylogroup C, the pattern was reversed (27.6% of sites above the zone), and in phylogroup E the difference was not significant (54.7%, *p* = 0.104; 53.7% in a subsample, *p* = 0.21). This is the result of very low diversity in the latter two phylogroups, with average ANI between random pairs of strains being, respectively, 99,5% and 99,4% (at most 99,0% in other phylogroups).

**Figure 1.**
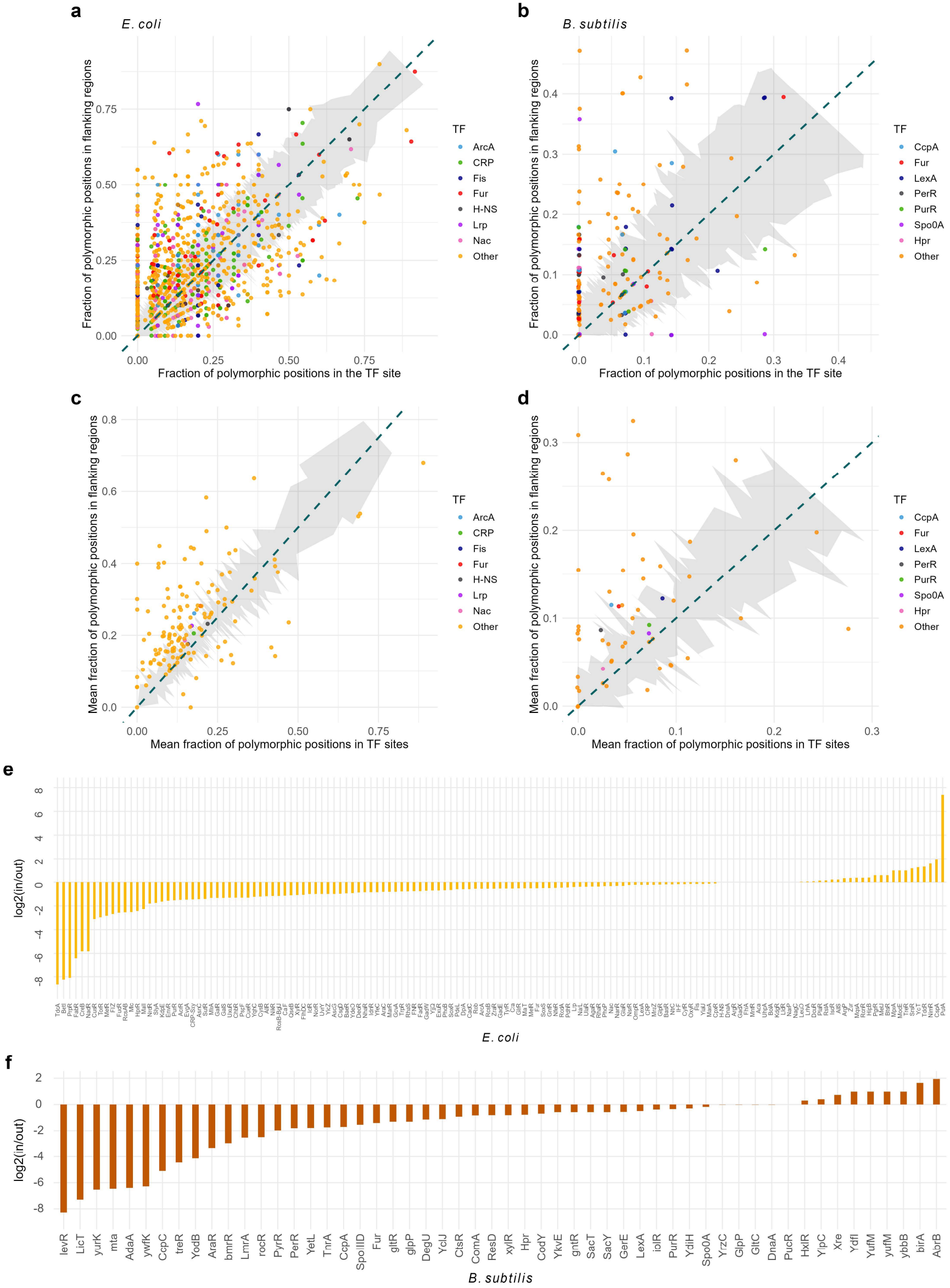
Conservation of transcription factor binding sites relative to their flanking regions in *E. coli* and *B. subtilis*. **(a,b)** Polymorphism fractions within TFBSs and their flanking regions in *E. coli* (a) and *B. subtilis* (b). The diagonal (y = x) represents an equal level of polymorphism, and the grey zone indicates the neutral zone defined as one standard deviation of the distribution of distances from the diagonal obtained by randomization. Binding sites of transcription factors represented by more than 27 sites in *E. coli* and more than 7 sites in *B. subtilis* are shown in the legend. **(c, d)** Mean polymorphism fractions within and outside binding sites of the same transcription factors in *E. coli* (c) and *B. subtilis* (d); the same factors as in (a) and (b), respectively, are highlighted. **(e, f)** Histograms of the log_2_ ratio between the mean polymorphism fraction within the binding sites and that in their flanking regions for each transcription factor in *E. coli* (e) and *B. subtilis* (f).

**Table 1.** Distribution of transcription factor binding sites and mean polymorphism fractions at the transcription-factor level relative to the neutral zone, with the results of binomial tests.

| **Group** | **Above zone** | **Below zone** | **Within neutral zone** | **% above zone** | ***p*-value** |
|---|---|---|---|---|---|
| *E. coli* TFBS | 471 | 167 | 710 | 73.8 | 1.89 × 10<sup>−34</sup> |
| *E. coli* TF-level mean | 95 | 14 | 36 | 87.2 | 5.77 × 10<sup>−16</sup> |
| *B. subtilis* TFBS | 70 | 13 | 119 | 84.3 | 1.33 × 10<sup>−10</sup> |
| *B. subtilis* TF-level mean | 23 | 4 | 27 | 85.2 | 0.0003 |

We next averaged polymorphism fractions across binding sites associated with the same transcription factor to assess conservation at the transcription-factor level. This resulted in 145 transcription factors in *E. coli* and 54 in *B. subtilis*. In *E. coli*, 87.2% of factors were above the neutral zone, compared with 85.2% in *B. subtilis* (Figure 1c, d; Table 1).

To characterize the magnitude of the observed differences, we calculated the log_2_-ratio of the mean polymorphism fraction within transcription factor binding sites to that in their flanking regions. Across all transcription factors, the median log_2_ ratio was −0.53 in *E. coli* and −0.81 in *B. subtilis*, corresponding to 1.45- and 1.75-fold lower polymorphism within binding sites, respectively (Figure 1e, f). Applying the same log_2_ ratio metric to factors outside the neutral zone indicated 1.74-fold lower polymorphism within binding sites in *E. coli* and 3.35-fold lower polymorphism in *B. subtilis*. Overall, TFBSs showed lower levels of polymorphism than their flanking regions in both organisms, and this pattern was even stronger at the transcription factor level.

We further examined differences between the flanking regions and whether TFBS conservation was associated with gene orientation. The right flanks were slightly but significantly more conserved than the left flanks (paired Wilcoxon test, *p* = 0.0003, Supplementary Figure S5). The conservation of TFBS did not depend on the orientation of neighboring genes (Fisher’s exact test, *p* = 0.21, Supplementary Figure S6).

We next examined whether TFBS conservation was associated with structural features of binding sites. No correlation was found between the palindromic ratio of a transcription factor and its log_2_ conservation ratio (Spearman’s ρ = −0.112, *p* = 0.563, Supplementary Figure S7).

Finally, we compared TFBS conservation across transcription factor families and DNA-binding domain types. The median conservation was negative in most families, and no systematic differences were observed between domain types. Among the families examined, TetR/AcrR, XRE, and MerR tended to show the highest conservation, whereas LytTR, MetJ, and FrmR/RcnR tended to show the lowest conservation (Figure 2).

**Figure 2.**
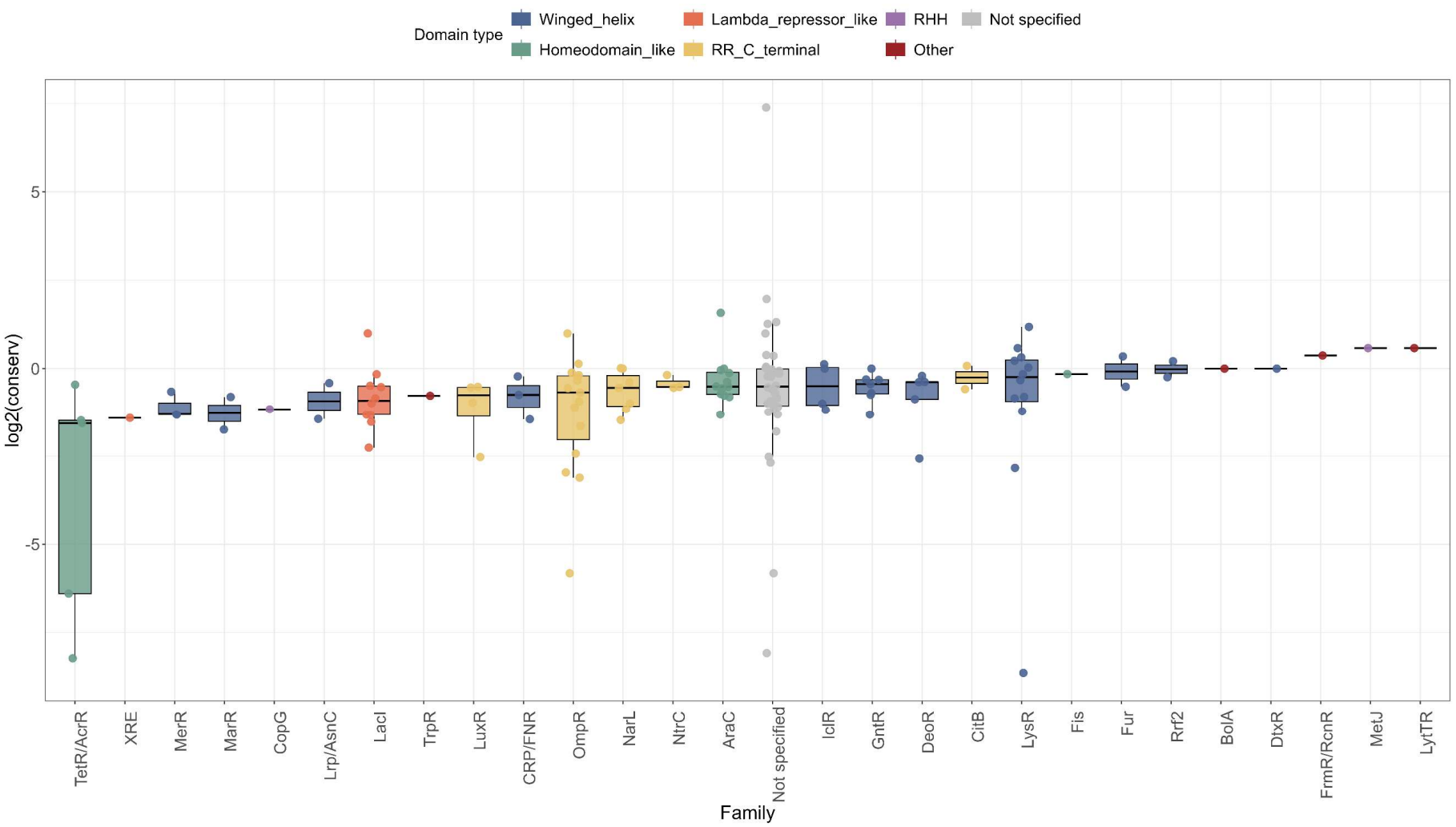
Conservation of transcription factor binding sites across transcription factor families in *E. coli*. Each point represents a transcription factor and shows the log_2_ ratio of the mean polymorphism fractions in binding sites and flanking regions. Families are ordered by the median value, from those having the most conserved to the least conserved sites. Colors indicate the type of DNA-binding domain assigned to each family: winged helix, homeodomain-like, lambda repressor-like, C-terminal effector domain of the bipartite response regulators (RR_C_terminal), ribbon-helix-helix (RHH), other structural classes, and not specified (factors without an assigned family).

### Promoters

We considered 480 proximal and 474 distal promoter elements in *B. subtilis* (the discrepancy caused by element flanks extending beyond intergenic regions), and 447 promoter elements of each type in *E. coli*. For the majority of these elements, no polymorphic positions were observed, resulting in a high number of zero values. In addition, the randomization procedure produced a relatively broad neutral zone, potentially due to the short lengths of the promoter elements (Figure 3). We therefore assessed promoter conservation using a categorical approach: each promoter was classified as containing either none or at least one polymorphic position within the element and within its flanking region. Conservation was then assessed using McNemar’s test on the resulting paired 2 × 2 tables.

**Figure 3.**
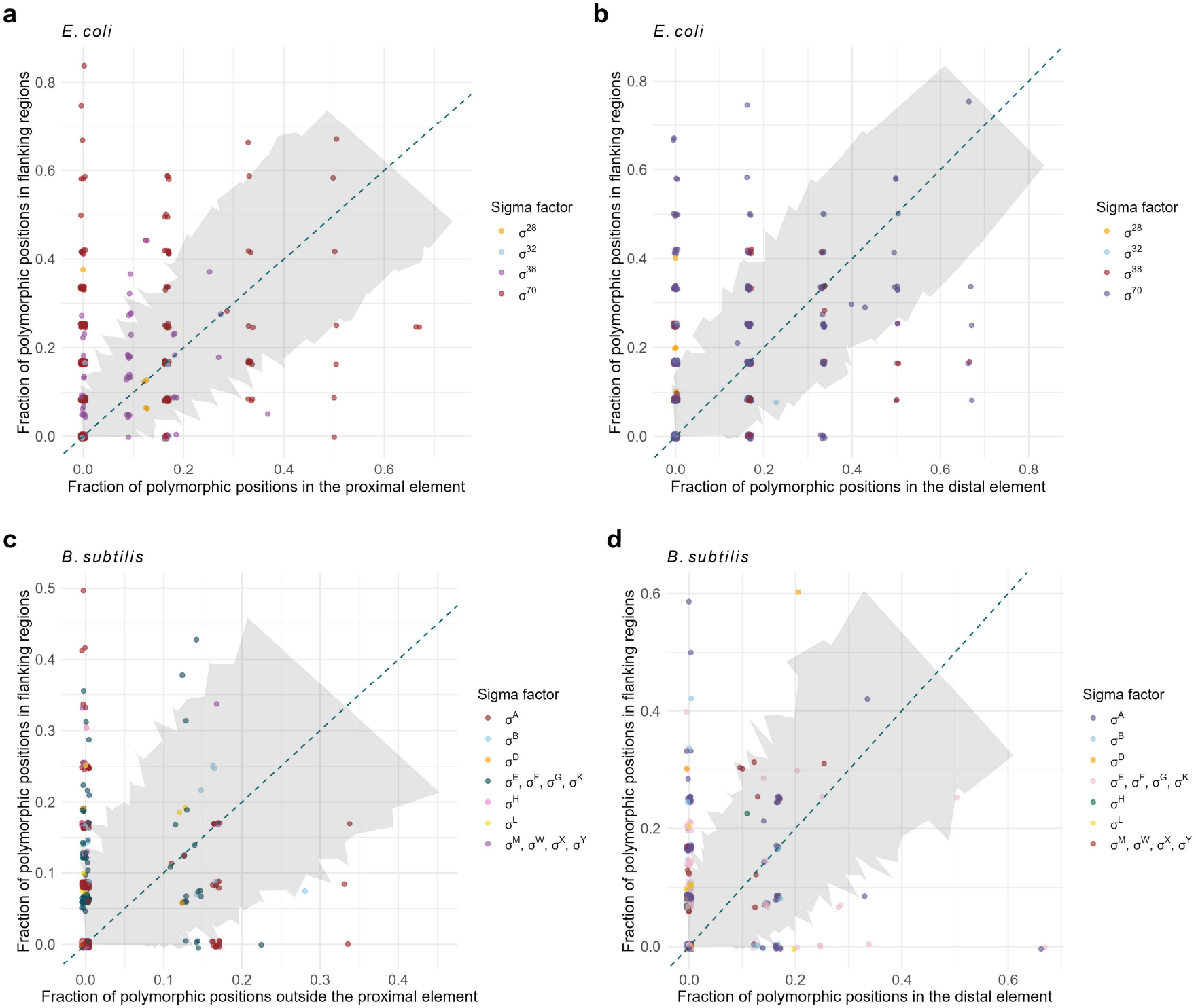
Conservation of proximal and distal promoter elements relative to their flanking regions in *B. subtilis* and *E. coli*. Polymorphism fractions within promoter elements and their flanking regions. The diagonal (y = x) represents an equal level of polymorphism, and the grey zone indicates the neutral zone defined as one standard deviation of the distribution of distances from the diagonal obtained by randomization. Different sigma factors are indicated by different colors and grouped according to their functional roles. **(a)** Proximal promoter elements in *E. coli.***(b)** Distal promoter elements in *E. coli.* **(c)** Proximal promoter elements in *B. subtilis.* **(d)** Distal promoter elements in *B. subtilis*.

For both proximal and distal promoter elements in both species, the promoter elements less frequently contained polymorphic positions than their respective flanking regions (*p* < 2.2 × 10⁻¹⁶ for all four comparisons; Table 2). Among promoters with polymorphisms detected both within the promoter and in the flanking regions, the median log_2_ ratio was close to zero, indicating comparable levels of polymorphism.

**Table 2.** Categorical comparison of polymorphism presence in promoter elements and their flanking regions, and between proximal and distal elements. Each cell shows the number of promoters in each category: the first value indicates the number of polymorphic positions in the first region (0 or >0), the second value indicates the same for the respective second region.

| **Species** | **Comparison** | **0 / 0** | **>0 / 0** | **0 / >0** | **>0 / >0** | ***p*-value** |
|---|---|---|---|---|---|---|
| *E. coli* | Proximal element / flanking region | 95 | 18 | 206 | 128 | <2.2 × 10<sup>-16</sup> |
|  | Distal element / flanking region | 80 | 27 | 193 | 147 | <2.2 × 10<sup>-16</sup> |
|  | Proximal element / distal element | 211 | 62 | 90 | 84 | 0.029 |
| *B. subtilis* | Proximal element / flanking region | 237 | 17 | 184 | 42 | <2.2 × 10<sup>-16</sup> |
|  | Distal element / flanking region | 213 | 21 | 193 | 47 | <2.2 × 10<sup>-16</sup> |
|  | Proximal element / distal element | 361 | 54 | 45 | 14 | 0.42 |

(Supplementary Figure S8, Supplementary Figure S9). Thus, promoters and their flanks differed mainly in the presence or absence of polymorphic positions, not in the fraction of such positions among promoters polymorphic in both regions.

We next compared two elements within the same promoters. In *B. subtilis*, proximal and distal elements showed similar conservation states (McNemar’s test, *p* = 0.42). In *E. coli*, proximal elements less frequently contained polymorphic positions than distal elements (McNemar’s test, *p* = 0.029).

Conservation states of the proximal and distal elements were also positively associated. In *B. subtilis*, promoters with a conserved proximal element had higher odds of also having a conserved distal element (OR = 2.08, χ²-test, *p* = 0.045). The association was stronger in *E. coli* (OR = 3.18, χ²-test, *p* = 3.47 × 10⁻⁸).

### Non-coding RNAs

We next examined sequence conservation of non-coding RNAs relative to their surrounding regions. We identified 25 non-coding RNA in *E. coli* and 26 in *B. subtilis*, including multiple copies of some RNAs. In both organisms, most non-coding RNAs outside the neutral zone showed lower polymorphism fractions than their flanking regions. In *E. coli*, 14 non-coding RNAs were above the neutral zone and 4 were below it (77.8%, binomial test, *p* = 0.031). In *B. subtilis*, 13 were above and 4 were below the neutral zone (76.5%, *p* = 0.049), with the *p*-value close to the significance threshold (Figure 4a, b). The relative conservation of regulatory RNA elements and small RNA genes showed opposite trends in the two species: in *B. subtilis*, regulatory RNA elements more often fell above the neutral zone, whereas in *E. coli*, this was more common for small RNA genes.

**Figure 4.**
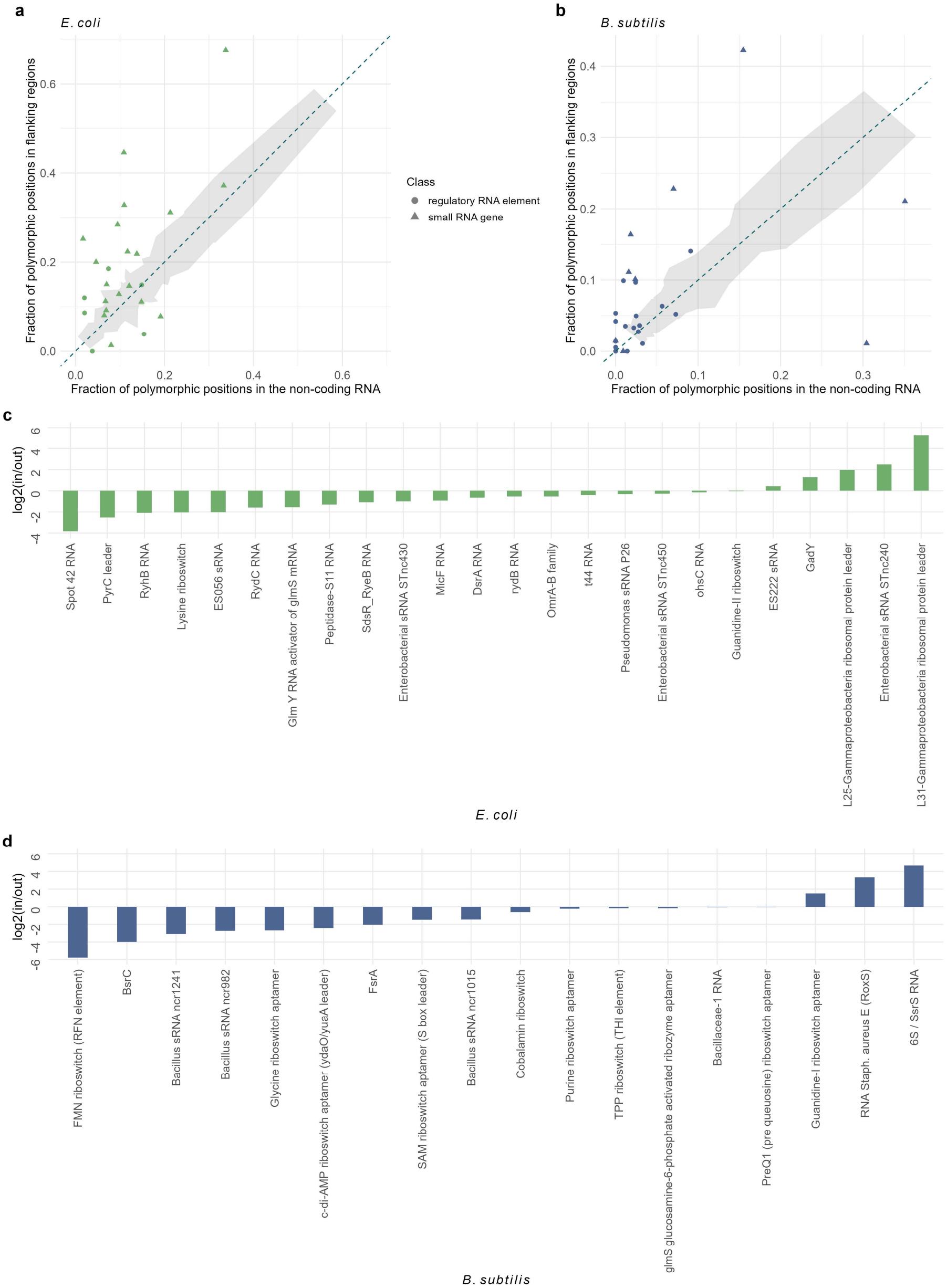
Conservation of non-coding RNAs relative to their flanking regions in *E. coli* and *B. subtilis.* **(a, b)** Polymorphism fractions within non-coding RNAs and their flanking regions in *E. coli* (a) and *B. subtilis* (b). Regulatory RNA elements are shown as circles and small RNA genes, as triangles. The diagonal (y = x) represents an equal level of polymorphism, and the grey zone indicates the neutral zone defined as one standard deviation of the distribution of distances from the diagonal obtained by randomization. **(c, d)** Histograms of the log_2_ ratio between the mean polymorphism fraction within non-coding RNAs and their flanking regions in *E. coli* (c) and *B. subtilis* (d).

We then averaged polymorphism fractions across genomic copies and examined the distribution of the log_2_ ratio of polymorphism within non-coding RNAs to that in their flanking regions (Figure 4c, d). The distribution was shifted towards negative values in both organisms. In *E. coli*, the median corresponded to a 1.73-fold lower polymorphism fraction within non-coding RNAs than in their flanking regions, whereas in *B. subtilis*, the corresponding value was 2-fold lower.

### Internal conservation of regulatory elements

For σ^70^ and σ^A^ promoters, we also compared per-position polymorphism frequency with per-position information content calculated for all promoters in *E. coli* and *B. subtilis*, respectively (Figure 5). In both species, the polymorphism frequency varied across positions and broadly followed the pattern of the information content: positions with higher information content generally showed lower polymorphism frequencies. This relationship was more clearly observed in *B. subtilis*. The resulting sequence logos were consistent with the canonical −10 and −35 promoter motifs.

**Figure 5.**
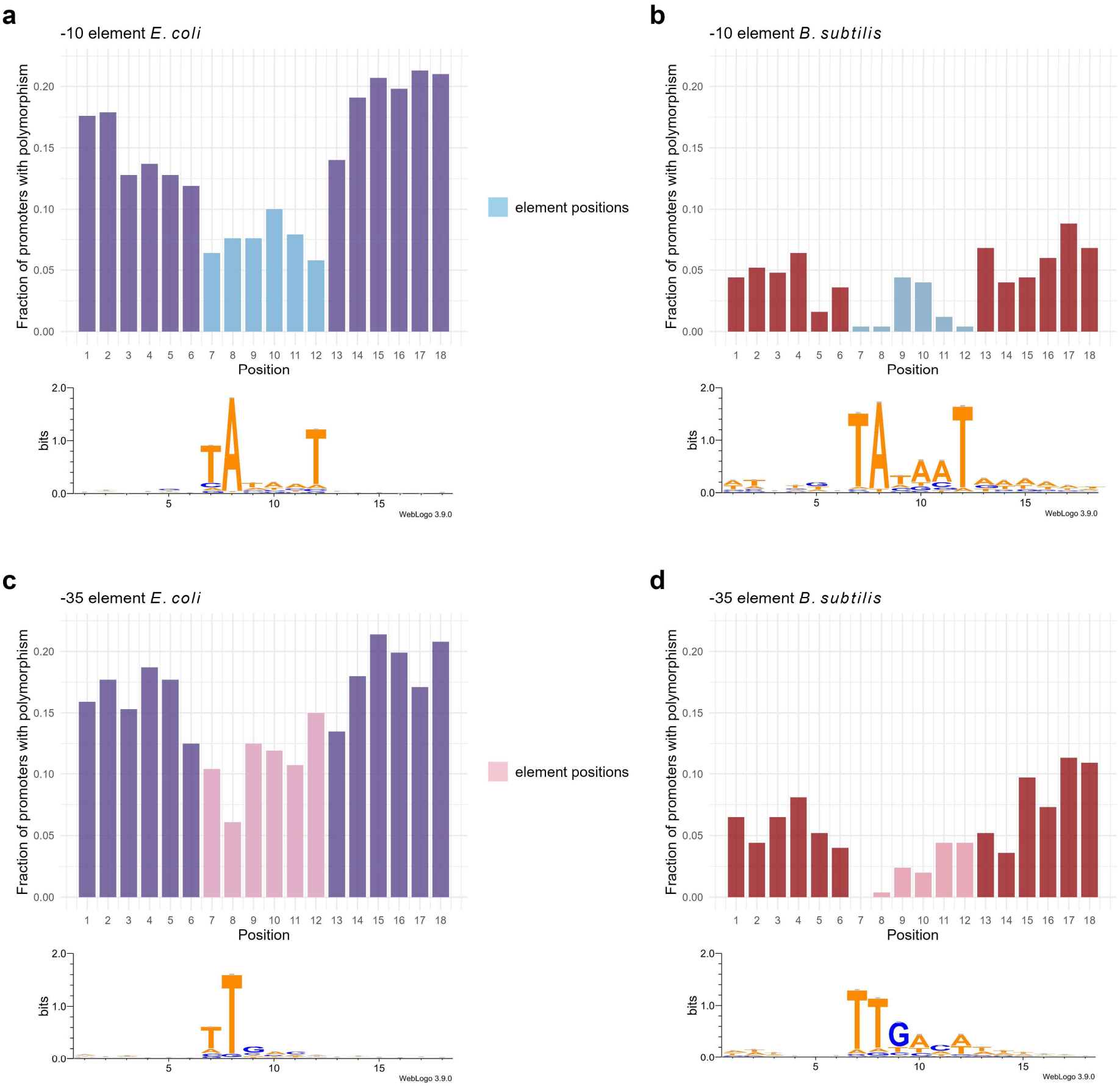
Per-position polymorphism frequency and sequence logos for promoter elements in *E. coli* and *B. subtilis*. Fraction of promoters with a polymorphism at each position of the promoter elements and their flanking regions, with the corresponding sequence logos. **(a)** −10 element in *E. coli*. **(b)** −10 element in *B. subtilis*. **(c)** −35 element in *E. coli*. **(d)** −35 element in *B. subtilis*.

To assess whether RNA secondary structure is associated with sequence conservation, we compared the fraction of polymorphic positions between paired and unpaired bases in RNA structures. Because this analysis did not require flanking sequences, it included a larger set of non-coding RNAs than the element-versus-flank comparison described above. In *B. subtilis*, 33 non-coding RNAs were included in the analysis. Paired positions showed a significantly lower fraction of polymorphisms than unpaired positions (the Wilcoxon signed-rank test, *p* = 0.037; median difference = −0.0107), indicating stronger conservation of bases involved in base pairing (Figure 6a). In *E. coli*, 36 non-coding RNAs were included, and no significant difference in the fraction of polymorphic positions was observed between paired and unpaired positions (the Wilcoxon signed-rank test, *p* = 0.51; median difference = −0.0018).

**Figure 6.**
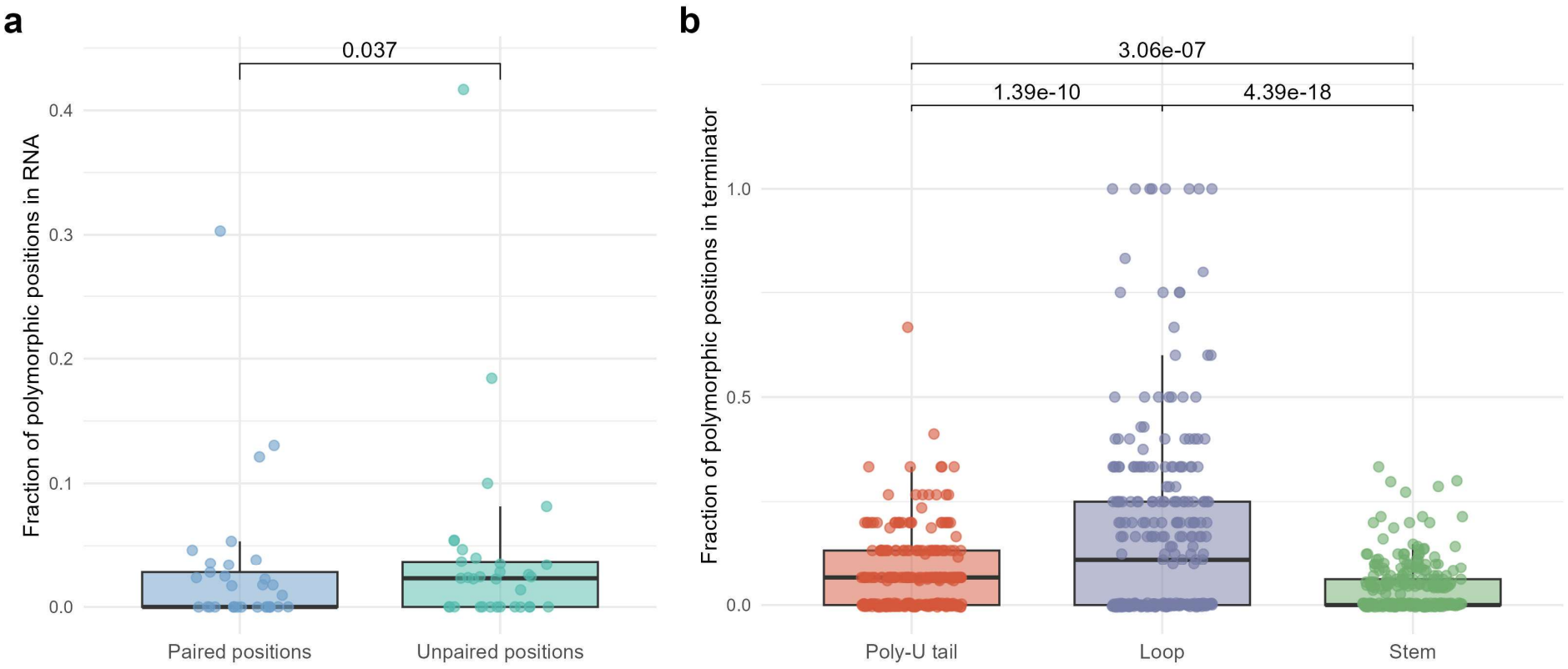
Polymorphism rates in structural elements. **(a)** Fraction of polymorphic positions in paired versus unpaired positions of non-coding RNA secondary structures. **(b)** Fraction of polymorphic positions in the poly-U tail, hairpin loop, and hairpin stem of terminators. P-values shown above boxplots

Analysis of terminator conservation relative to the flanking regions did not reveal a consistent difference in polymorphism (data not shown). The number of elements available for comparison using both flanking regions was limited, and the analysis using a single flanking region did not reveal the pattern observed for other regulatory elements.

We further compared the fraction of polymorphic positions among different structural regions of *B. subtilis* terminators. The analysis included 262 terminator alignments. A significant overall difference was observed among three structural regions (the Friedman test, *p* = 4.38 × 10⁹). Pairwise comparisons with the Holm correction showed that the fraction of polymorphic positions was lowest in the hairpin stem, intermediate in the terminal tail, and highest in the loop (Figure 6b).

We also observed patterns consistent with compensatory substitutions in the terminator stem. In three cases, the predominant canonical pair was accompanied by non-complementary intermediates and, less frequently, an alternative canonical pair. One case involved the first base pair of the hairpin, which is inherently less stable. The other two were located in the middle of the stem, in the terminators of *yqiW* (A–T: 195, A–C: 152, G–C: 7) and *yxxF* (C–G: 188, T–G: 104, T–A: 4). The presence of both non-complementary and alternative canonical pairs is consistent with compensatory substitutions that restore base pairing.

## Discussion

Our results show that the conservation of regulatory elements can be detected even at within-species evolutionary distances. This extends the logic underlying phylogenetic footprinting and shadowing to a much shorter evolutionary timescale [12–15]. Across three classes of regulatory elements and in both bacterial species, sequence conservation was higher within the elements than in their flanking regions, suggesting stronger purifying selection on the elements due to their role in the regulation of transcription. However, for some individual elements, the conservation was not higher compared to their flanking regions. One possible explanation is that the flanking sequence itself may contain additional regulatory elements, increasing its conservation. Another possibility is that some annotated elements may be not functional in a subset of strains, and hence not experience selective pressure.

The neutral zone in the conservation scatterplots comparing regulatory elements and their flanks, estimated by randomization, was wider for promoter elements and transcription factor binding sites than for non-coding RNAs. This reflects greater statistical noise in polymorphism-fraction estimates for shorter sequences. Nevertheless, the consistent directional asymmetry among elements falling outside the neutral zone supports a conservation signal despite this element-level noise. At that, within the neutral zone many more elements fall above the diagonal than below it — while conservation of individual element is not significant, the overall trend is maintained. Indeed, aggregating transcription factor binding sites at the factor level reduced the noise, and a higher fraction of factors than that of individual sites showed greater conservation of the element than its flank, suggesting that averaging across multiple sites produced a more consistent signal.

Conservation of binding sites was reproduced in most *E. coli* phylogroups and in subsamples of equal size, so it is not driven by a single lineage. The effect was not significant or even reversed in phylogroups E and C. These phylogroups demonstrated the lowest within-group diversity, and in addition, phylogroup C had a higher proportion of elements with no polymorphic positions in both the element and its flanks, which reduces the power of the test. Subsampling demonstrated that the effect is less pronounced on smaller gene sets, which is natural given the high level of genome similarity and, consequently, decreased chance of observing polymorphisms in such groups.

On the other side, conservation of binding sites was not associated with the type of DNA-binding domain, the palindromicity of the site or the orientation of the neighboring genes, which suggests that the observed effect reflects a general constraint on binding sites.

Many promoter elements showed no polymorphic positions, as did their flanking regions. In *E. coli*, proximal elements showed greater conservation than distal elements. We also observed a positive association between conservation of the two elements within the same promoter, which may indicate that some promoters are subject to stronger purifying selection than others. Promoter positions showed a correlation between evolutionary conservation, reflected by the absence of polymorphism, and functional conservation, reflected by the information content across the set of non-homologous promoters from one genome. Positions with higher information content tended to show lower levels of within-species polymorphism, indicating that positions with stronger nucleotide preferences across promoters were also more conserved.

Although the direction of non-coding RNA results matched the other element classes, the statistical significance was lower (*p* = 0.031–0.049). This likely reflects the small number of annotated non-coding RNAs available in both species, together with the use of a single flanking region for some sequences. Conservation also varied across different parts of the elements. Paired positions were more conserved than unpaired positions in *B. subtilis*, although this relationship was weaker and not significant in *E. coli*. This weaker signal may indicate that unpaired positions are not necessarily free of functional constraint. For example, loop residues can participate in tertiary interactions and ligand recognition [32, 33].

Unlike other element classes, terminators did not show a clear pattern of conservation relative to their flanking sequence. The comparison was limited by the small number of elements for which both flanking regions were available, while analysis using a single flanking region did not reveal the pattern observed for other regulatory elements. The level of сonservation also differed between terminator components. The hairpin stem was the most conserved region, consistent with the need to maintain complementary base-pairing, whereas the loop was the least conserved, suggesting weaker sequence constraint [6]. The poly-U tail showed intermediate conservation, although homopolymeric tracts are prone to sequencing errors that may lead to higher estimates of polymorphism [34].

Compensatory substitutions were too rare in our dataset for a systematic analysis, so we present them only as illustrative examples. A previous study of closely related *Bacillus cereus* strains found that 89.5% of AU to GC compensatory switches proceeded through a GU wobble intermediate, whereas only 10.5% proceeded through a non-wobble AC intermediate [35]. This difference is consistent with the lower destabilizing effect of GU wobble pairs on the RNA stem. Both of our examples involve an AU to GC switch: the *yxxF* terminator shows a GU intermediate, consistent with the predominant pattern reported previously, whereas the *yqiW* terminator shows an AC intermediate, corresponding to the less common pattern.

Together, these results show that patterns of within-species variation can distinguish regulatory elements from their surrounding sequence. This approach could provide an additional source of evidence for identifying candidate regulatory regions in less-studied bacterial species, including pathogens, where experimental regulatory annotation is limited but large collections of genome sequences are available. It might be a good addition to the analysis of interspecies conservation (so-called phylogenetic footprinting) specifically useful in studying regulation of species-specific genes or genes lacking orthologs in closely related species, and in the analysis of species-specific regulatory patterns.

## Statement on generative AI use

During the preparation of this manuscript, ChatGPT (OpenAI) was used to improve grammar and language. The authors reviewed and edited the text and confirm the originality and accuracy of the manuscript.

## Data availability

The data and code supporting the findings of this study are available on GitHub (https://github.com/mikhailova-es/regulatory-elements-conservation) and have been archived on Zenodo (https://doi.org/10.5281/zenodo.24756315).

## Supplementary Material

Supplementary Figures S1–S9 are provided in a separate PDF file. Supplementary Tables S1-S2 is provided as a separate Excel file.

