## Supplementary figures S1-S9 for "Conservation of regulatory elements in bacterial genomes"

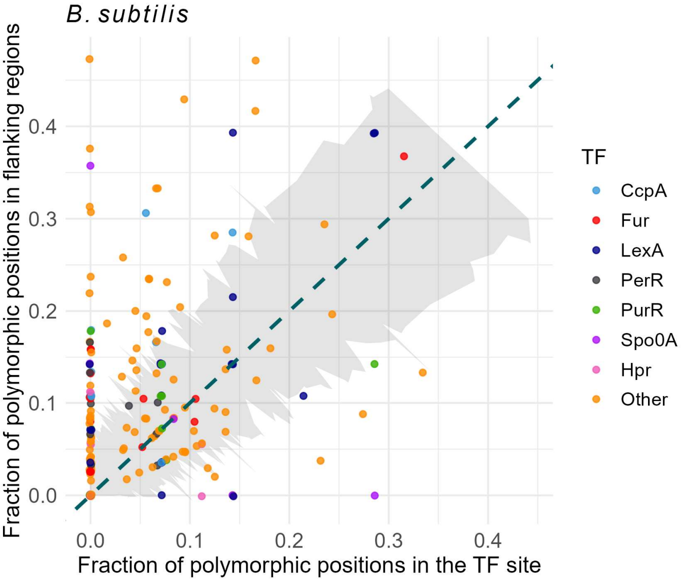



**Supplementary Figure S1. Conservation of *B. subtilis* TFBSs based on orthologous groups constructed using Panaroo.** The polymorphism fraction within each TFBS is plotted against the mean polymorphism fraction in its flanking regions. Of the sites outside the neutral zone, 82.9% fell above (binomial test, $p = 1.13 \times 10^{-9}$).

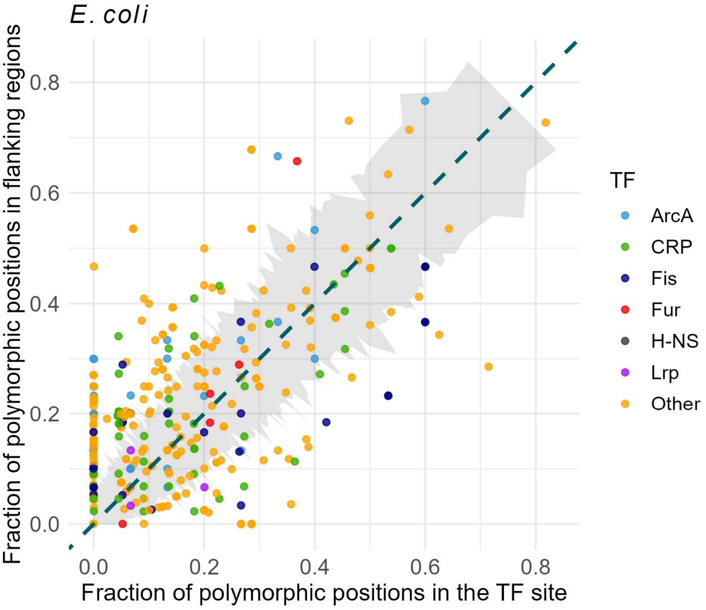



**Supplementary Figure S2. Conservation of *E. coli* weak-evidence TFBS.** Polymorphism fractions within binding sites and in their flanking regions. 70.5% of the sites outside the zone are above it (binomial test, $p = 1.47 \times 10^{-8}$).

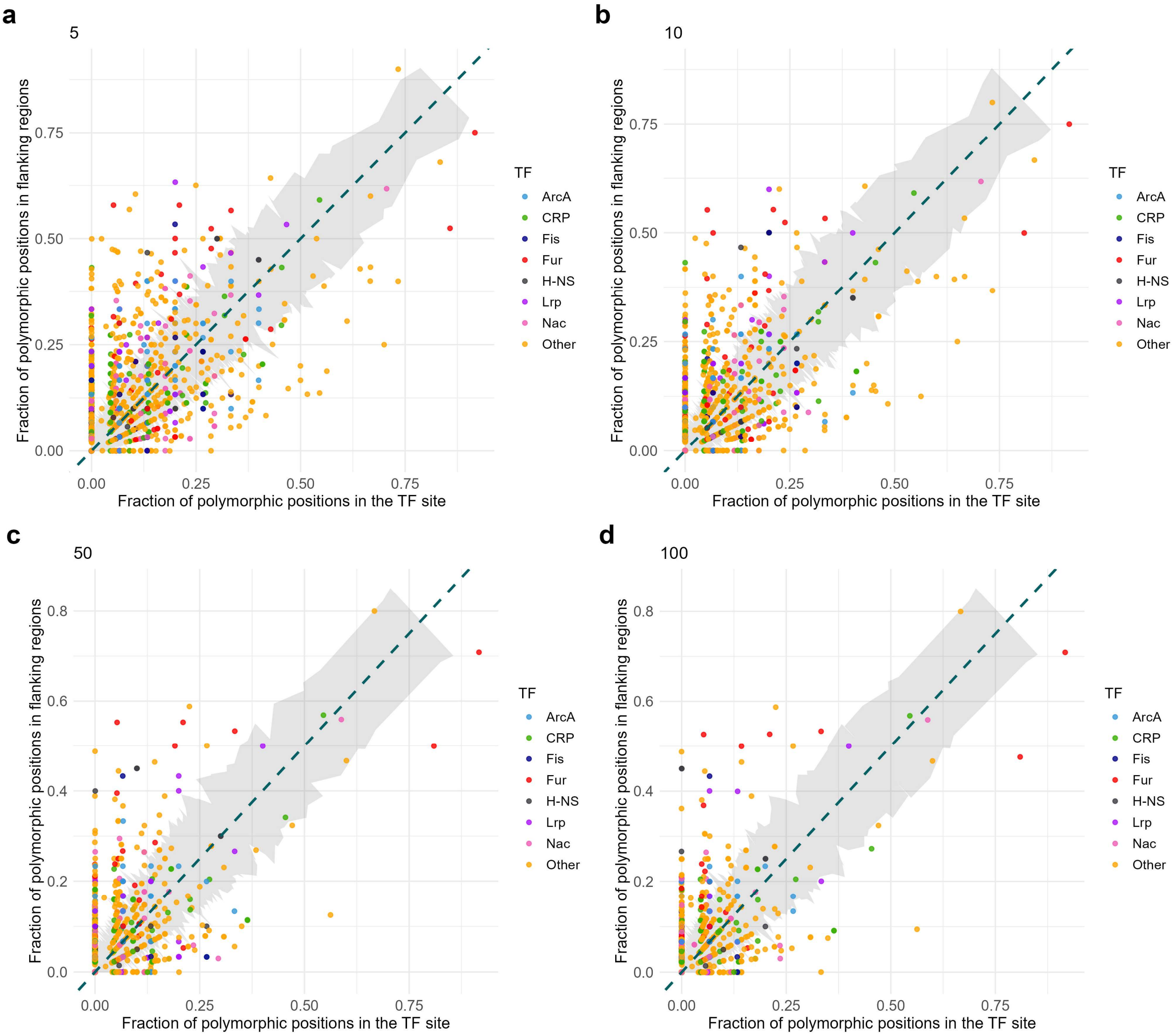


**Supplementary Figure S3. Sensitivity of TFBS conservation patterns to the threshold on the minimal frequency of the minor variant.** Each panel shows the comparison of polymorphic positions within TFBSs with that in the flanking region using a different minimum occurrence threshold for polymorphic positions: **(a)** 5, **(b)** 10, **(c)** 50, **(d)** 100 sequences. The diagonal ($y = x$) represents an equal level of polymorphism, and the grey zone indicates the neutral zone defined as one standard deviation of the distribution of distances from the diagonal obtained by randomization. The percentages of TFBSs falling above the neutral zone were 74.7%, 73.1%, 74.4% and 70%, respectively.

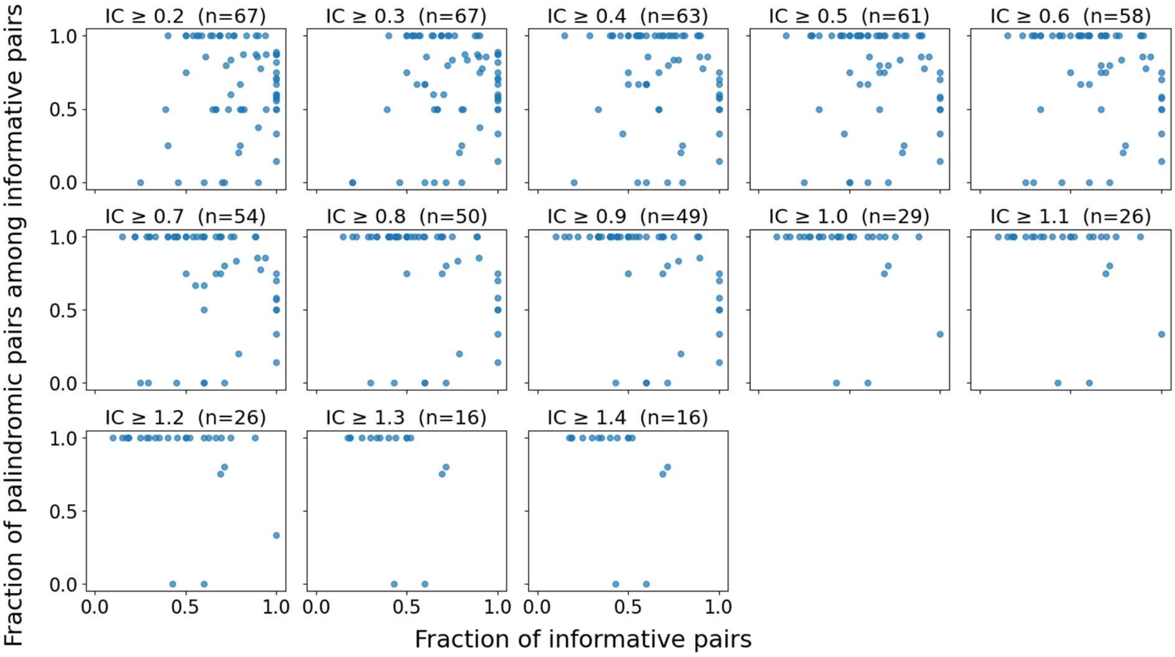


**Supplementary Figure S4. Selection of the IC threshold for the palindromicity analysis.** The x-axis is the fraction of informative pairs of positions among all pairs of the site, and the y-axis is the fraction of palindromic pairs among the informative pairs.

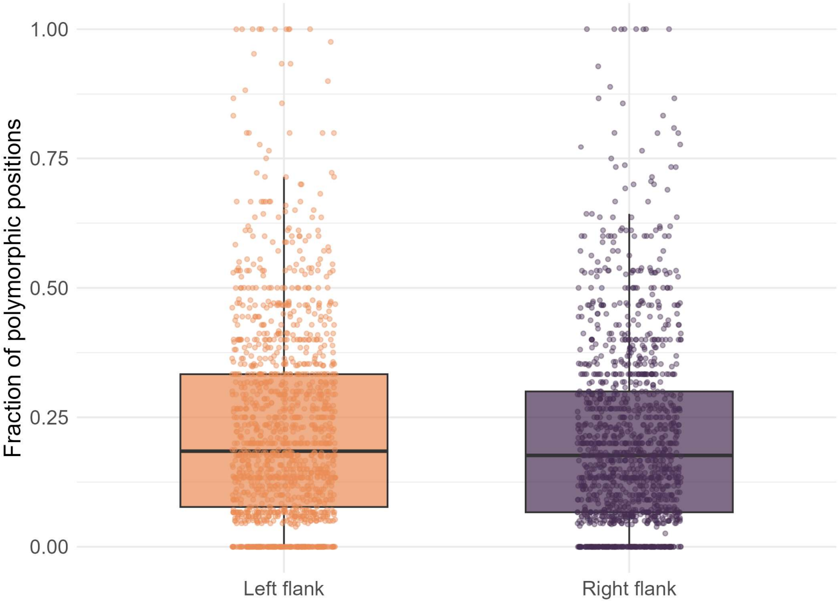


**Supplementary Figure S5. Polymorphism in the left and right flanking regions of TFBS in *E. coli*.** Fraction of polymorphic positions in the flanking region located upstream (left) and downstream (right) of each binding site. The median fraction was 0.185 in the left and 0.176 in the right flank. The difference is statistically significant (paired Wilcoxon signed-rank test, $p = 3.4 \times 10^{-4}$)

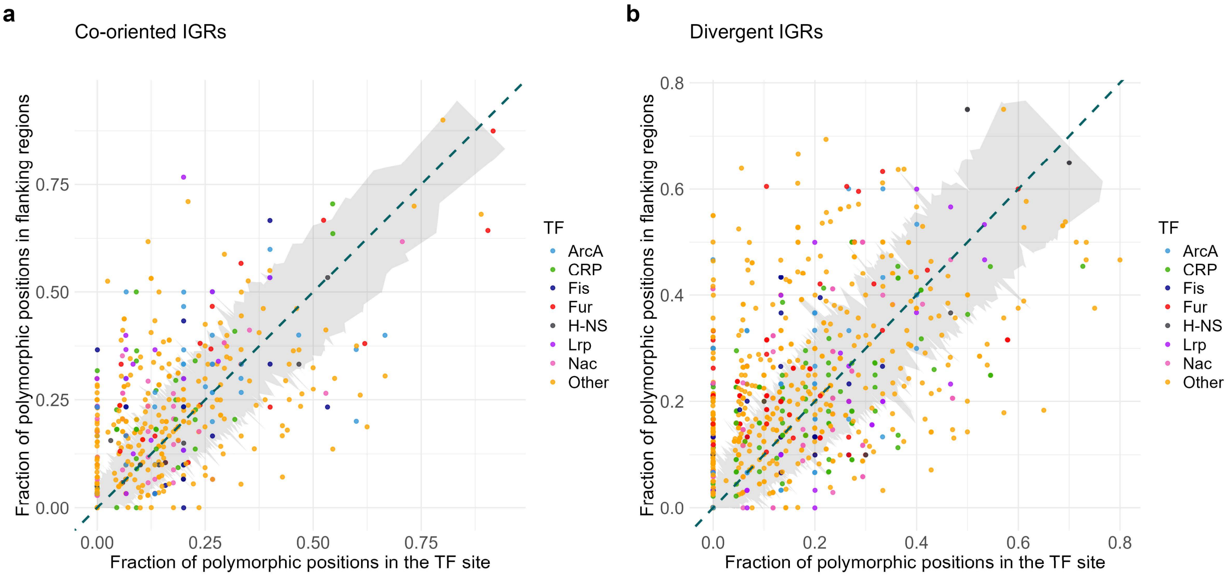


**Supplementary Figure S6. Conservation *of E. coli* TFBS relative to flanking regions in intergenic regions with different orientation of the flanking genes.** Polymorphism fractions within binding sites and in their flanking regions for sites located in **(a)** co-oriented and **(b)** divergent intergenic regions. Among sites outside the neutral zone, 70.6% (binomial test, $p = 1.9 \times 10^{-9}$) in co-oriented and 75.4% ($p = 1.0 \times 10^{-26}$) in divergent regions. The proportions do not differ between the two region types (Fisher's exact test, $p = 0.21$)

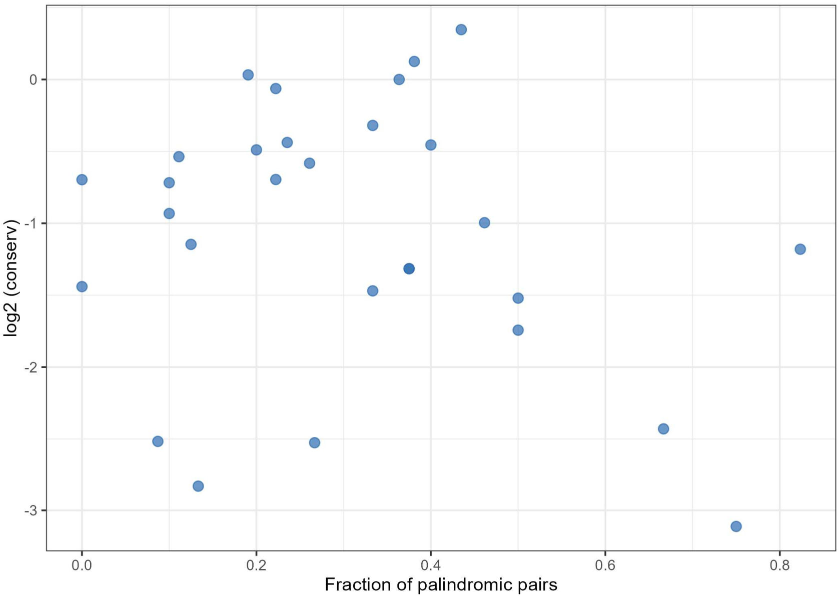


**Supplementary Figure S7. Relationship between palindromicity and conservation of TFBS in *E. coli*.** The x-axis is the fraction of palindromic pairs; the y-axis is the $\log_2$ ratio of the mean polymorphism fraction within the binding sites to that in their flanking regions. No significant association was observed (Spearman's $\rho = -0.112$, $p = 0.563$)

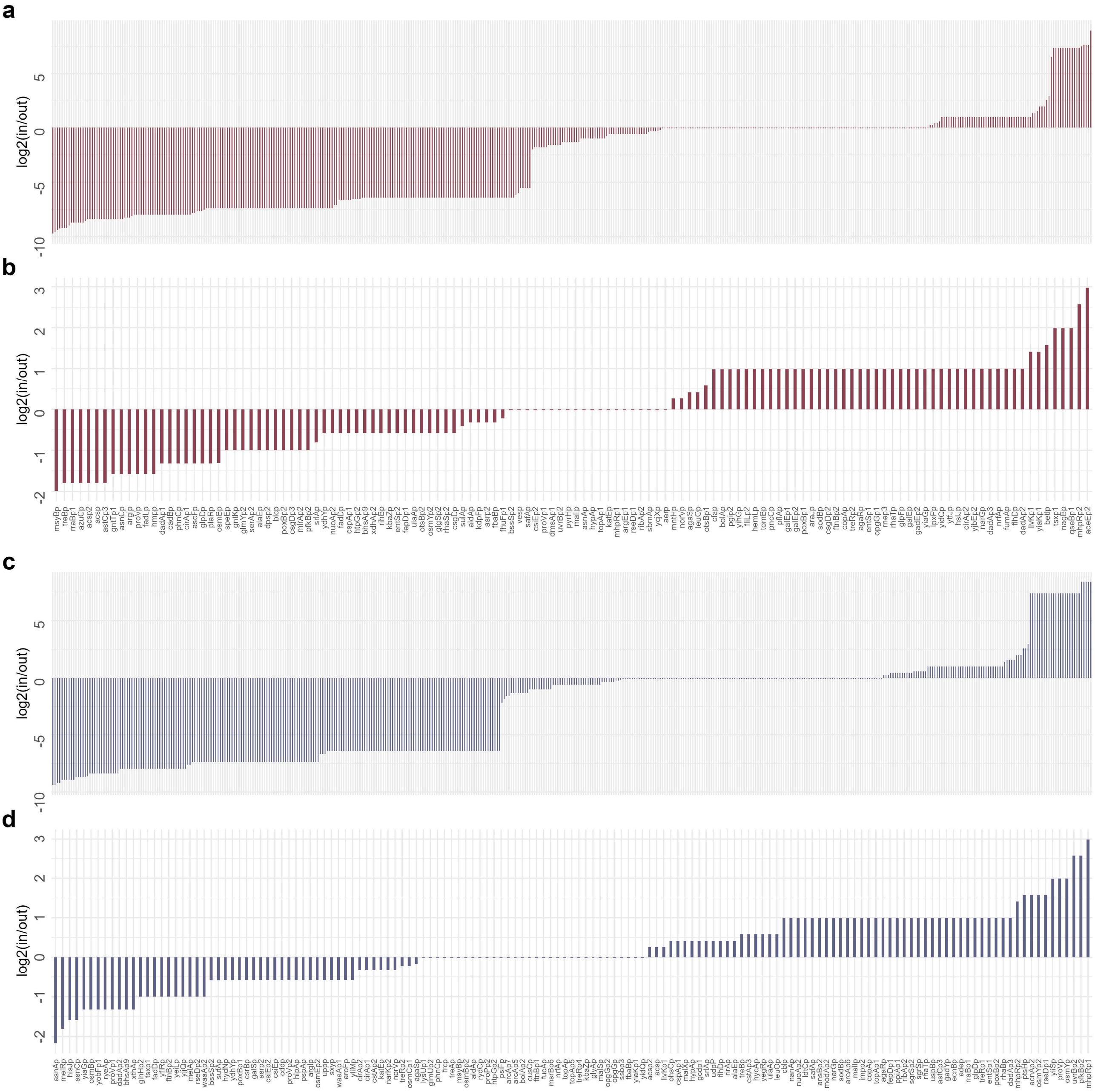


**Supplementary Figure S8. Histograms of the $\log_2$ ratio between the mean polymorphism fraction within promoter elements and their flanking regions in *E. coli*. (a)** Proximal promoter elements across all promoters. **(b)** Proximal promoter elements for promoters with non-zero polymorphism in both the element and its flanking regions; the median $\log_2$ ratio is 0. **(c)** Distal promoter elements across all promoters. **(d)** Distal promoter elements for promoters with non-zero polymorphism in both the element and its flanking regions; the median $\log_2$ ratio is 0.

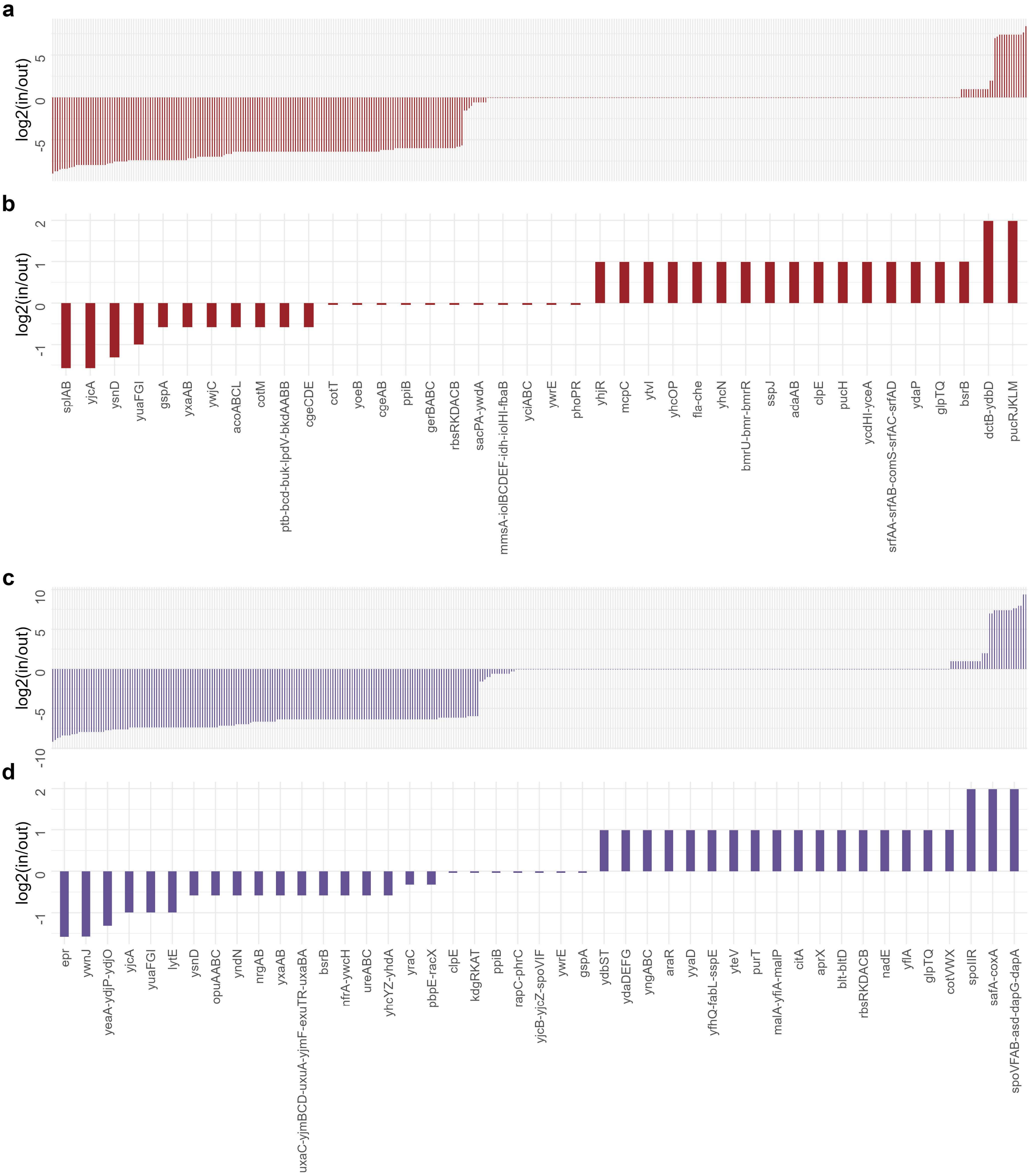



**Supplementary Figure S9. Histograms of the $\log_2$ ratio between the mean polymorphism fraction within promoter elements and their flanking regions in *B. subtilis*.** **(a)** Proximal promoter elements across all promoters. **(b)** Proximal promoter elements for promoters with non-zero polymorphism in both the element and its flanking regions; the median $\log_2$ ratio is 0. **(c)** Distal promoter elements across all promoters. **(d)** Distal promoter elements for promoters with non-zero polymorphism in both the element and its flanking regions; the median $\log_2$ ratio is 0.
